# OpenMS Skills enables agentic AI for mass spectrometry data analysis

**DOI:** 10.64898/2026.12.07.772098

**Authors:** Jiayi Li, Jiaqing Li, Joshua Charkow, Hannes Röst

## Abstract

Mass spectrometry is a foundational technology in biomedical research, enabling large-scale measurements of biomolecules such as peptides, proteins and metabolites. Analyzing these data requires computational methods tailored to each experiment. Here we introduce OpenMS Skills, an agent-native interface for mass spectrometry data analysis that builds on OpenMS and provides 158 reusable skills. It enables AI agents to use established software, interpret experimental signals, and develop new analytical methods. Across 151 OpenMS TOPP tools, access to tool-specific skills reduced total wall-clock time by 45.6% and token use by 53.8% while maintaining a tool-level running success rate of 100%. Agentic analysis can also be highly reproducible. Across 100 independent runs of a multistep lipidomics workflow, an AI agent consistently reproduced the data preparation results. For novel method development, an AI agent independently developed ChatMRM, a skill for targeted peptide identification in multiple reaction monitoring (MRM) data. At an empirical false discovery rate of 5% or less, ChatMRM correctly identified 97.4% of manually annotated peptides, performing comparably to DeepMRM. In a label-free proteomics benchmark, an agent built and executed workflows that captured the expected changes in protein abundance from raw mass spectrometry data. OpenMS Skills enables agents to adapt analyses to experimental goals and make newly developed methods available as reusable skills for future experiments.

## Introduction

Large-scale measurements of proteins and metabolites are central to understanding how biological systems function and change. These measurements help link cellular biochemistry to physiological phenotypes. Mass spectrometry (MS), often coupled with liquid chromatography, enables the identification and quantification of these molecules in complex biological samples and is widely used in proteomics, metabolomics, and lipidomics^1–3^. Turning these measurements into biological insights often requires a series of interdependent computational steps tailored to the experimental design, instrument configuration, and analytical goals.

Many of these steps are supported by established software. ProteoWizard MSConvert^4^ is widely used for data format conversion. Spectronaut^5^, DIA-NN^6^, and OpenSWATH^7^ are established tools for data-independent acquisition (DIA) proteomics. MS-DIAL^8–10^ supports the analysis of data-dependent acquisition (DDA) and DIA data in metabolomics and lipidomics. Skyline^11–13^ enables chromatogram visualization and manual inspection. OpenMS^14–16^ offers ready-to-use workflows for routine analyses, modular TOPP^17^ tools for building custom workflows, and a core library for developing new algorithms. For each experiment, researchers still need to select and configure appropriate methods, connect successive analysis steps, and assess the reliability of the results. Furthermore, adapting existing methods or developing new ones for new experimental designs or acquisition strategies can take considerable time and computational expertise.

Large language model (LLM) agents offer a way to adapt computational analyses to the needs of individual experiments. Biomedical agents such as Biomni^18^ and CellVoyager^19^ have shown that artificial intelligence (AI) agents can plan analyses, write and execute code, and use the results to guide subsequent steps. An agent harness provides the execution environment for these activities^20^, and reusable skills give agents access to executable procedures for specific tasks^21^. Voyager^21^ demonstrated that agents can also develop their own skills and reuse them in later tasks. In mass spectrometry, our previous work with ChatDIA^22^ and OpenLipid^23^ showed that LLMs can interpret experimental signals in proteomics and lipidomics. Together, these advances motivate an agent-native interface for mass spectrometry analysis that enables AI agents to use established software, interpret experimental signals, and develop reusable analytical methods.

Here, we present OpenMS Skills, an agent-native interface for mass spectrometry analysis. Built on OpenMS, it brings together computational methods, guidance on their use, and analytical workflows in a collection of reusable skills. Researchers can describe an analytical goal in natural language and either specify a workflow or let AI agents design one suited to the experimental question. The agents utilize relevant skills to carry out the analysis. Skills such as ChatDIA and OpenLipid also enable agents to interpret measured signals directly and explain how the data support their analytical decisions. When an analytical question calls for a new approach, agents can independently design and test new algorithms or workflows. The resulting methods can be added to the collection as reusable skills for future analyses.

OpenMS Skills comprises five top-level skills and 153 tool-specific subskills. We evaluated the framework across four mass spectrometry analysis tasks. On the OpenMS TOPP benchmark, access to the openms-topp skill and its tool-specific subskills reduced total wall-clock time by 45.6% and total token use by 53.8%, while maintaining tool-level success. Across 100 independent runs, the agent used the OpenLipid skill to reproducibly prepare LLM request inputs for peak selection. ChatMRM, a skill independently developed by an AI agent, correctly matched 97.4% of manually annotated peaks, compared with 97.0% for DeepMRM^24^, at an empirical false discovery rate of 5% or less. In a label-free DDA proteomics benchmark, the agent built and executed workflows from raw mass spectrometry data that captured the expected changes in protein abundance. Together, these results show that OpenMS Skills enables AI agents to execute established analyses, adapt workflows to experimental goals, and develop reusable analytical methods.

## Materials and Methods

### OpenMS Skills

We developed OpenMS Skills, a collection of agent skills for mass spectrometry data analysis. The collection is packaged as a plugin for agent harnesses such as OpenAI Codex and includes five top-level skills covering OpenMS installation and maintenance, use of existing tools, and large language model (LLM)-based analysis workflows.

The openms-install skill supports installation, verification, and maintenance of OpenMS^14–16^. The openms-topp skill guides agents in selecting, configuring, and running OpenMS TOPP^17^ command-line tools. It contains 153 tool-specific subskills, one for each TOPP command-line tool declared in the OpenMS source. The other three skills implement ChatDIA^22^ for targeted DIA proteomics, OpenLipid^23^ for targeted DIA lipidomics, and ChatMRM for MRM and SRM data analysis.

### Benchmarking AI agent execution of TOPP tools

We benchmarked AI agent execution of official OpenMS (v3.6.0)^16^ tests for 151 of the 153 TOPP command-line tools. FeatureLinkerWNet was unavailable in the installed package, and OpenMSInfo had no corresponding official tests. Test plans were defined before execution based on the dependencies available in each environment.

The agent used GPT-6 Luna at high reasoning effort through the OpenAI Codex SDK (v0.163.0). For each tool, the same prompt instructed the agent to locate resources, run the assigned tests, and save a CTest report. We performed three independent replicates per tool in each condition, with or without access to the openms-topp skill and its tool-specific subskills. Each replicate allowed up to three attempts in fresh sessions and stopped after the first pass.

An attempt passed if the CTest report accounted for all assigned tests and recorded no failures or errors. A tool was counted as successful if at least one replicate passed in that condition. Wall-clock time and token use were summed across attempts and averaged across replicates for each tool and condition. Overall reductions were calculated from totals across tools.

### Repeated, independent execution of the OpenLipid workflow by an AI agent

Public lipidomics data for NIST SRM 1950 human plasma were obtained from the RIKEN DROPMet repository (DM0050)^25^. The data were acquired on a SCIEX ZenoTOF 7600. We used five SWATH-DIA files in each of the positive and negative ionization modes, with each file covering a distinct precursor m/z range. The input data also included lipid identifications from MS-DIAL (v5.1.230414)^10^ alignment of six plasma DDA runs^25^.

We performed 100 independent runs in fresh agent sessions using the same input data and task prompt. The agent used GPT-6 Luna at high reasoning effort through the OpenAI Codex SDK (v0.163.0). In each run, the agent used the OpenLipid skill to construct assay libraries from the DDA identifications, extract ion chromatograms (XICs) from the DIA data, and prepare three independent LLM requests per lipid target for peak selection.

We validated input coverage, assay libraries, XICs, LLM-ready inputs, and LLM request structure and settings. Input coverage was checked against the expected DIA file list. We compared the assay libraries, XICs, and prepared LLM inputs (prompts and chromatogram arrays) from each run with their counterparts from the data preparation stage of the original OpenLipid study^23^. We allowed for small numerical differences due to floating-point precision and rounding. We recorded wall-clock time and input, output, and reasoning token counts for the agent’s analysis stage.

### Development and evaluation of ChatMRM

We used public MRM data from an epithelial ovarian cancer study^26^ (MassIVE MSV000084048), focusing on runs labeled Dataset 2 in the deposited sample metadata. The accompanying transition list specified transitions for the light and heavy forms of 78 peptide targets. An AI agent developed ChatMRM by drawing on OpenLipid, ChatDIA, and OpenMS Skills and inspecting one MRM run from the dataset. We evaluated ChatMRM on three randomly selected runs from the same dataset, all distinct from the development run.

The agent used the ChatMRM skill and the transition list to prepare XICs and LLM requests. We ran the agent through the OpenAI Codex SDK (v0.163.0) and used GPT-6 Luna at high reasoning effort for both agent execution and peak selection. Each light or heavy peptide target was analyzed separately in three independent LLM replicates. The predictions for each target were combined using the majority ensemble described in our previous OpenLipid study^23^.

We manually annotated peak presence and retention-time boundaries for 234 light and 234 heavy peptide targets. We compared ChatMRM and DeepMRM (Git commit f9dddba)^24^ on the 234 light targets, of which 230 had an annotated peak. For each target, we retained DeepMRM’s top-ranked peak group and corresponding score from its analysis of paired light and heavy XICs. A candidate matched the manual annotation if their retention-time intervals had an intersection over union of at least 0.50.

Empirical FDR and coverage were calculated across method-specific score thresholds. Empirical FDR was the fraction of accepted candidates that were incorrect, and coverage was the fraction of evaluated targets with an accepted candidate. Identification rate was the fraction of manually annotated peaks recovered at the threshold that maximized coverage while keeping empirical FDR at or below 5%. Input, output, and reasoning token counts were summarized per request across the 702 LLM requests for light-peptide targets.

### Label-free protein quantification with OpenMS Skills

We used public DDA proteomics data^27^ from PRIDE (PXD001385), acquired on a quadrupole orbitrap mass spectrometer (Q Exactive Plus, Thermo Scientific). The dataset comprised 12 runs, with three technical replicates at each of four *E. coli* digest spike-in levels (3, 7.5, 10, and 15 ng) in a constant background of 200 ng HeLa digest. Both the reproduction of published results and the mass spectrometry data analysis used GPT-6.2 Sol at high reasoning effort through the OpenAI Codex SDK (v0.163.0).

The published protein abundance table was generated from data processed with the Expressionist data analysis system (v8.2.4, Genedata)^27^. In an independent session, we asked the agent to reproduce the published results for quantification accuracy and technical repeatability from this table. The agent generated plots and compared the recalculated medians with the values reported in the original study.

The three mass spectrometry data analysis conditions were run in independent agent sessions using the same 12 RAW files, the deposited reference FASTA, OpenMS Skills, and OpenMS (v3.6.0). In the “Paper provided” condition, the agent used the original paper and methods supplement to guide its analysis. In the “No paper” condition, the agent chose the tools and assembled the workflow based on the experimental design and analysis goals. In the “Specified tool” condition, the agent received the same study information as in “No paper” and was directed to use the OpenMS ProteomicsLFQ tool.

Fold changes were calculated from mean protein-group abundances, requiring at least two valid technical replicates per level. Coverage was the number of *E. coli* protein groups quantified in all three replicates at each level. Matched comparisons used protein groups with identical UniProt accession membership and jointly valid replicates across the three agent workflows and the published benchmark. Differential abundance between 15 and 3 ng was assessed using two-sided Welch’s t-tests with Benjamini-Hochberg correction within each workflow.

## Results

### OpenMS Skills supports agentic analysis of mass spectrometry data

We developed OpenMS Skills to support AI agents in carrying out mass spectrometry analyses from instructions expressed in natural language (Figure 1). The framework spans three levels of analytical capability, from executing established methods to interpreting experimental signals and developing new methods.

**Figure 1.**
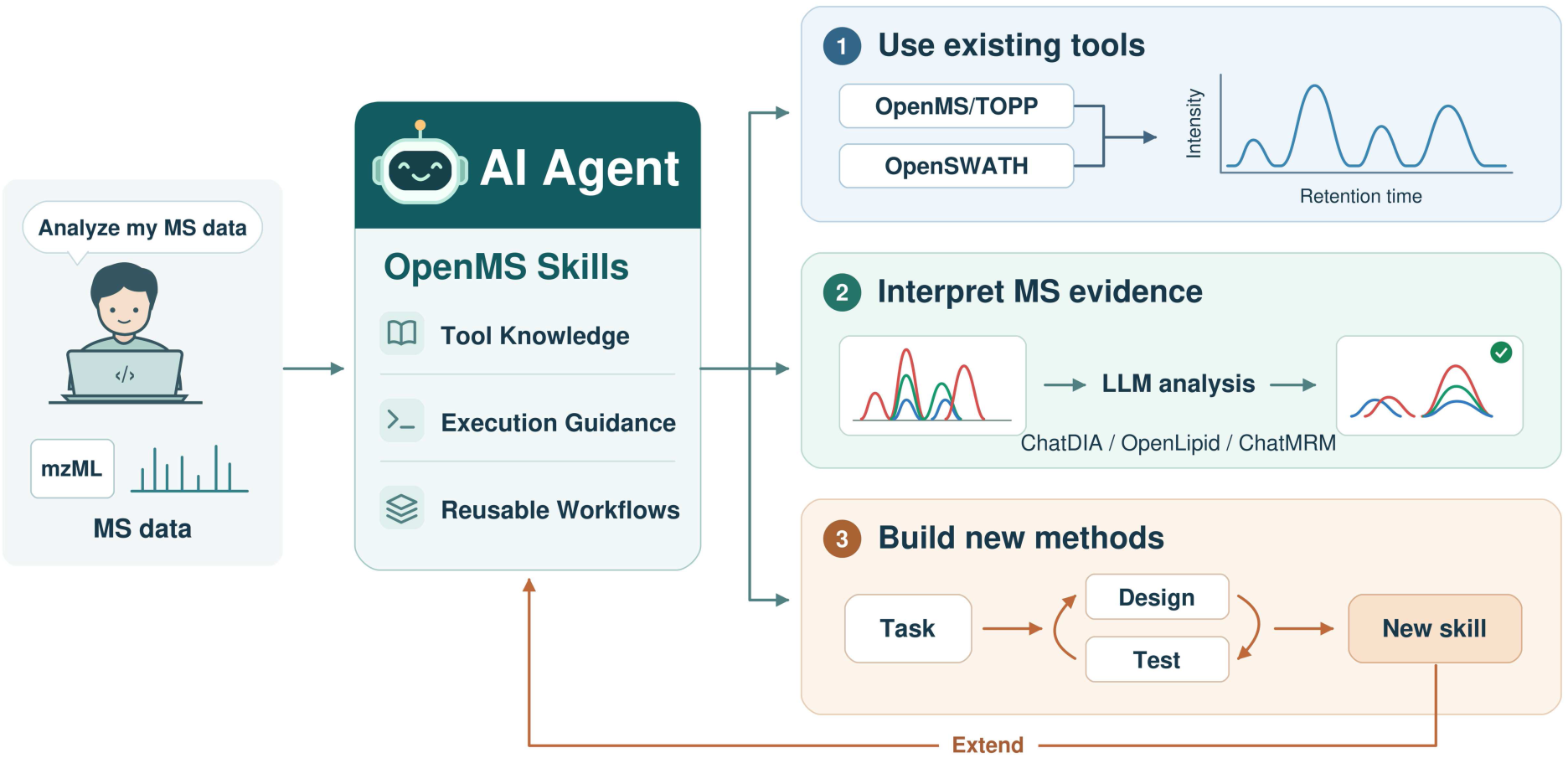
Overview of OpenMS Skills for agentic analysis of mass spectrometry data. A researcher provides mass spectrometry (MS) data and describes the analytical task to an AI agent in natural language. OpenMS Skills provides the agent with tool documentation, execution guidance, and reusable workflows. (1) The agent selects, configures, and runs established software, including OpenMS TOPP tools, to process MS data. (2) The agent uses large language model (LLM)-based workflows such as ChatDIA, OpenLipid, and ChatMRM to interpret MS evidence. (3) The agent can design and test new analytical methods and package the resulting algorithms or workflows as reusable skills.

At the first level, the agent selects and combines existing computational methods to carry out an analysis. We chose OpenMS^16^ as the computational basis because it provides a broad range of reusable algorithms for mass spectrometry analysis. With guidance from OpenMS Skills, the agent can consult the documentation and source code to understand how these algorithms work, access them through the OpenMS library, and combine TOPP command-line tools into workflows suited to the task.

At the second level, the agent uses large language models (LLMs) to interpret measured signals and make analytical judgments grounded in the data. ChatDIA, OpenLipid, and ChatMRM illustrate how this capability can be incorporated into reusable skills for different mass spectrometry applications.

At the third level, the agent draws on its ability to interpret mass spectrometry data when designing and testing new methods. Depending on the analytical question, it can build on existing OpenMS components or implement a new algorithm from scratch. The resulting method can be packaged as a reusable skill for subsequent analyses.

### OpenMS Skills helps agents run established tools more efficiently

To assess whether tool-specific guidance helps an AI agent use established mass spectrometry software, we compared its performance with and without the openms-topp skill using official tests for 151 OpenMS TOPP tools (Figure 2a). In both conditions, the agent passed the assigned tests for every tool in at least one of three independent replicates (Figure 2b). At the replicate level, 451 of 453 runs passed with the skill and 452 of 453 passed without it.

**Figure 2.**
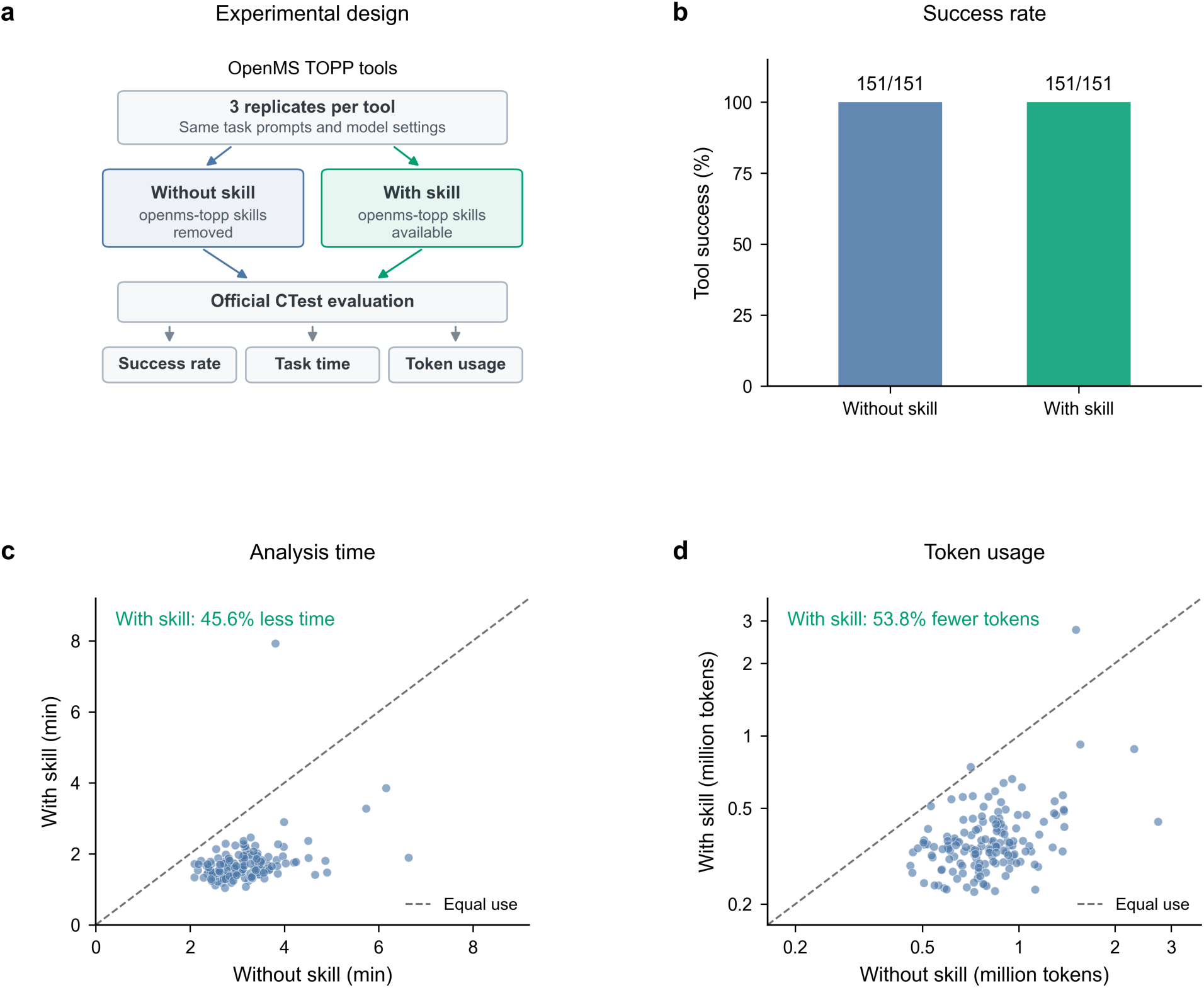
Benchmarking AI agent execution of OpenMS TOPP tests. (a) Evaluation design for 151 TOPP command-line tools. The agent ran the available official tests with and without access to the openms-topp skill and its tool-specific subskills. For each tool, both conditions used the same task prompt and model settings, with three independent replicates per condition. Test outcomes were determined from the test reports. (b) Tool-level success rate in each condition, defined as the percentage of tools with at least one passing replicate. (c) Paired comparison of wall-clock time per task run. (d) Paired comparison of total input and output token use on logarithmic axes. In (c) and (d), each point represents one tool, with values averaged across three replicates per condition. Both measures include all attempts. Dashed lines indicate equal use, and the annotated percentage reductions are calculated from totals across tools.

With the skill, total wall-clock time across all task runs was 45.6% lower (Figure 2c), and total token use was 53.8% lower (Figure 2d). Mean task time was lower for 150 of the 151 tools, and mean token use was lower for 149. These results show that an AI agent can reliably execute a broad range of established mass spectrometry tools and that tool-specific skills can improve execution efficiency.

### AI agents can execute mass spectrometry workflows reliably and reproducibly

To assess whether an AI agent could reliably execute a multistep mass spectrometry workflow, we used OpenLipid as a test case. In 100 independent runs, the agent used the OpenLipid skill and the same task prompt to analyze NIST SRM 1950 human plasma data acquired in positive and negative ionization modes. It constructed assay libraries from DDA identifications, extracted ion chromatograms (XICs) from the DIA data, and prepared LLM requests for peak selection (Figure 3a).

**Figure 3.**
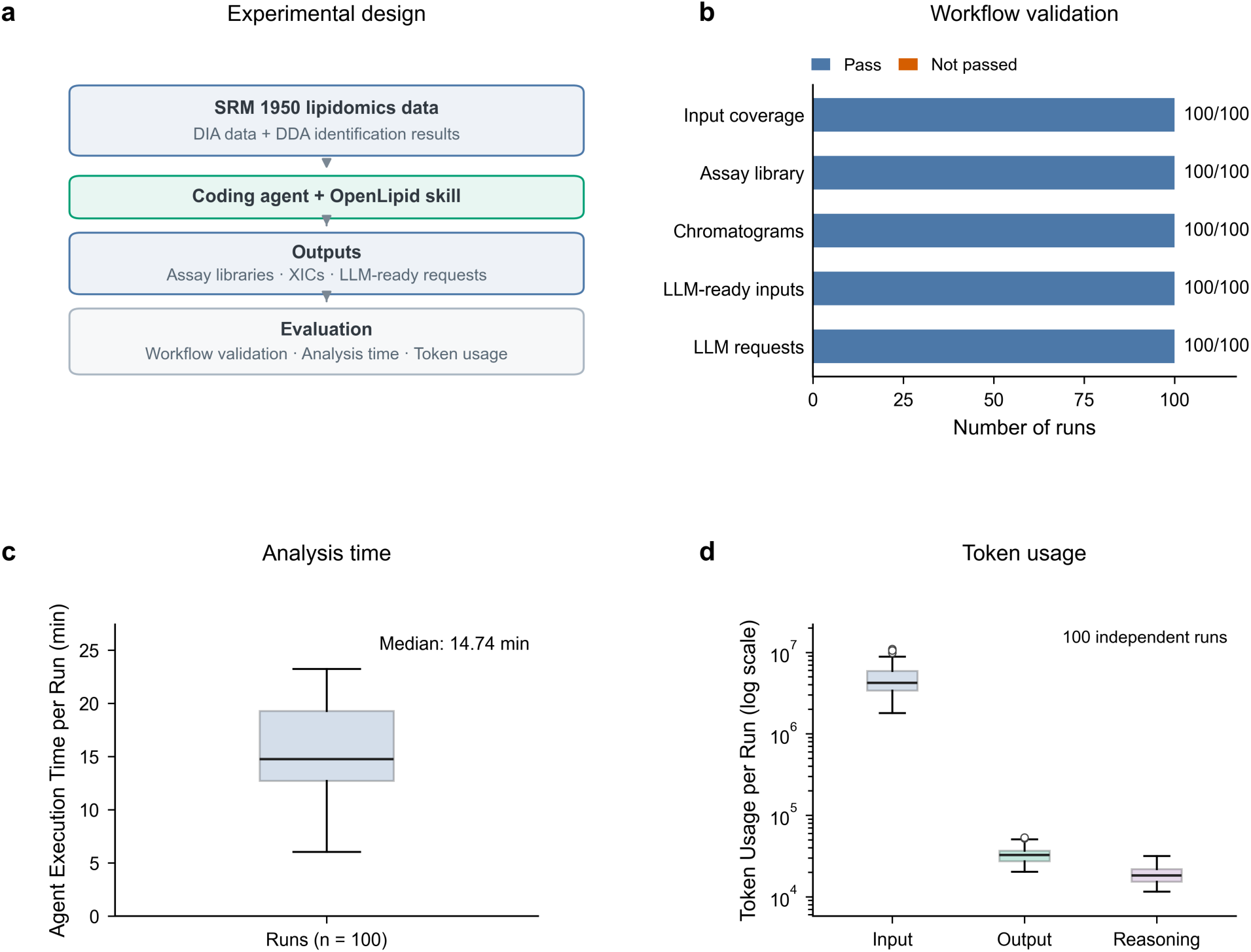
Evaluation of AI agents running the OpenLipid workflow. (a) Experimental design for 100 independent runs on SRM 1950 human plasma data acquired in positive and negative ionization modes. In each run, the agent used the OpenLipid skill to construct assay libraries from data-dependent acquisition (DDA) identifications, extract ion chromatograms (XICs) from data-independent acquisition (DIA) data, and prepare large language model (LLM) requests for peak selection. (b) Number of runs passing validation in each of five categories covering input coverage, assay libraries, chromatograms, LLM-ready inputs, and LLM requests. (c) Distribution of wall-clock time per run during the analysis stage. (d) Distribution of input, output, and reasoning token counts per run on a logarithmic scale. Output counts include reasoning tokens. In (c) and (d), boxes span the interquartile range, center lines indicate the median, whiskers extend to the most extreme observations within 1.5 times the interquartile range from the box edges, and circles indicate outliers.

All 100 runs passed validation for input coverage, assay libraries, XICs, LLM inputs, and LLM request structure and settings (Figure 3b). Each run produced 1,038 LLM requests for 346 lipid targets. The assay libraries, XICs, and prepared LLM inputs agreed with their counterparts from the data preparation stage of the original OpenLipid study^23^.

Median wall-clock time was 14.74 minutes per run, with an interquartile range of 12.73-19.27 min (Figure 3c). Median per-run counts were 4.23 million input tokens, 32,468 output tokens, and 18,241 reasoning tokens (Figure 3d). Reasoning tokens were included in the output counts. These results show that an AI agent can reliably execute a multistep lipidomics workflow and reproducibly prepare inputs for downstream peak selection.

### An AI agent develops a skill for peptide identification in MRM data

To test whether an AI agent could develop a skill for a specific mass spectrometry application, we asked it to build ChatMRM for targeted proteomics analysis of SRM/MRM data. The agent drew on OpenMS Skills, particularly OpenLipid and ChatDIA, and inspected one MRM run from a public epithelial ovarian cancer biomarker study^26^. It developed a workflow that uses a transition list to prepare extracted ion chromatograms and an LLM to select and score candidate peak groups (Figure 4a).

**Figure 4.**
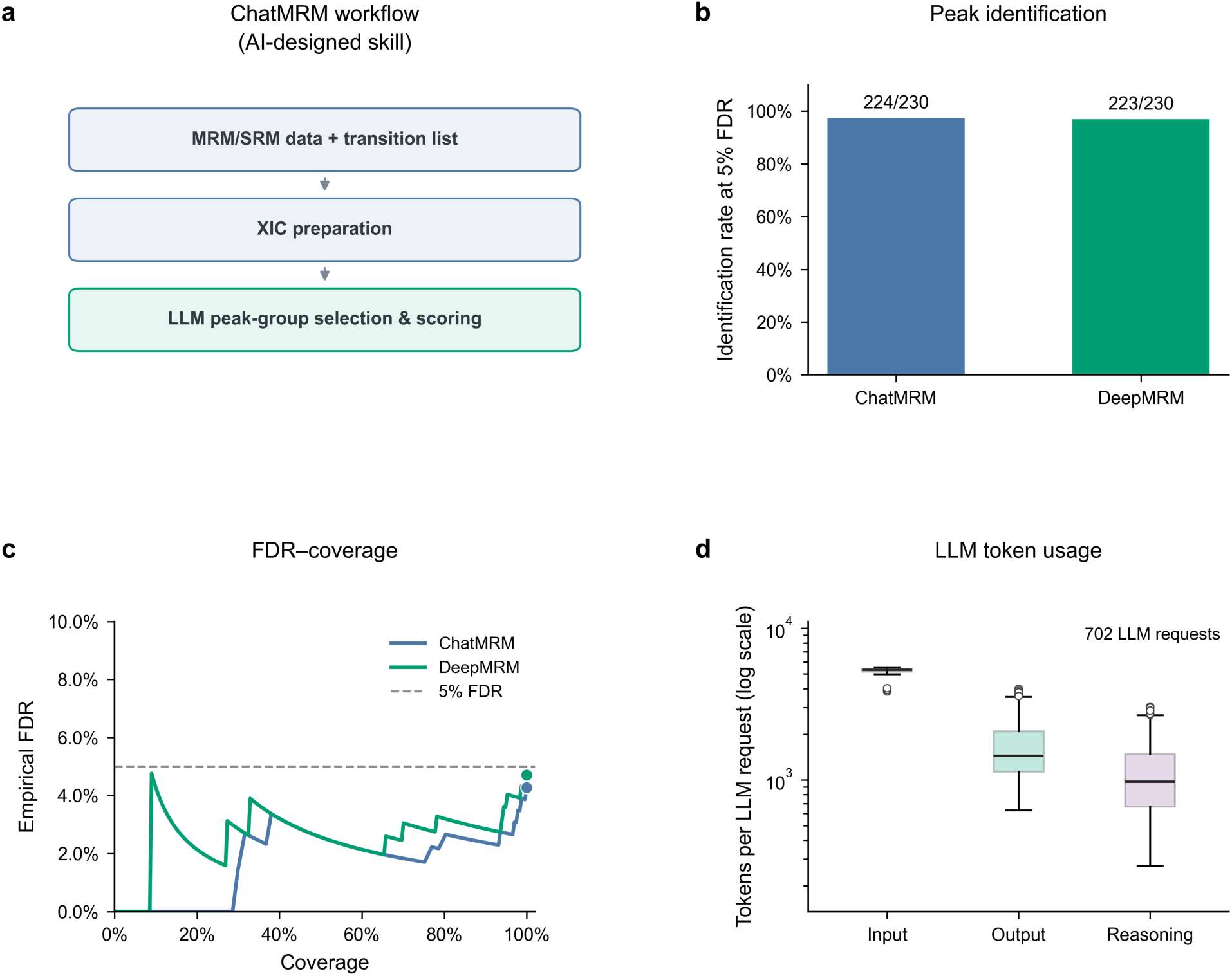
Evaluation of ChatMRM, an AI-developed skill for MRM data analysis. (a) ChatMRM uses a transition list to prepare extracted ion chromatograms from MRM/SRM data for large language model (LLM)-based peak selection and scoring. (b) Fraction of 230 manually annotated peaks correctly matched by ChatMRM and DeepMRM at an empirical false discovery rate (FDR) of 5% or less. (c) Empirical FDR-coverage curves for 234 light-peptide targets from three MRM runs. Circles mark the operating points shown in (b). In (b) and (c), ChatMRM results are based on a majority ensemble of three independent LLM replicates per target. (d) Distributions of input, output, and reasoning token counts across 702 LLM requests for peptide identification with ChatMRM, shown on a logarithmic scale. Output counts include reasoning tokens.

We evaluated ChatMRM on three randomly selected runs from the same dataset, all distinct from the development run. The comparison with DeepMRM^24^ covered 234 light-peptide targets, of which 230 had manually annotated peaks. At an empirical false discovery rate (FDR) of 5% or less, ChatMRM correctly matched 224 of the 230 annotated peaks (97.4%), compared with 223 (97.0%) for DeepMRM (Figure 4b). Both methods accepted candidates for all 234 targets, reaching full coverage at empirical FDRs of 4.27% and 4.70%, respectively (Figure 4c).

Across the 702 ChatMRM LLM requests for light-peptide XIC analysis, median input, output, and reasoning token counts per request were 5,324, 1,439, and 972, respectively (Figure 4d). These results show that an AI agent can develop a reusable skill for peptide identification that performs comparably to an established method on MRM data.

### An AI agent builds and executes workflows for label-free protein quantification

To assess whether an AI agent could independently identify and quantify proteins from raw mass spectrometry data, we used an established label-free DDA proteomics benchmark^27^. The study used four *E. coli* spike-in levels in a constant HeLa background, providing known spike-in ratios for assessing quantification accuracy. We first asked the agent to reproduce published results from the study’s protein abundance table. The agent recalculated median fold changes of 5.38, 1.99, and 1.62 for the expected 5-, 2-, and 1.5-fold contrasts, respectively. The three fold-change medians and the four median coefficients of variation across technical replicates agreed with the published values at their reported precision (Supplementary Figure 1).

In three independent sessions, the agent used OpenMS Skills to analyze the same 12 raw mass spectrometry files under different forms of guidance (Figure 5a). All three workflows converted RAW files to mzML using ThermoRawFileParser (v1.4.5)^28^ and identified peptides using Comet (v2026.01.1)^29^ through OpenMS CometAdapter. In the “Paper provided” condition, the agent drew on the published methods and selected FeatureFinderMultiplex for MS1 feature detection. In the “No paper” condition, the agent designed its own workflow and selected FeatureFinderMetabo in peptide mode after a pilot analysis. Both workflows applied retention-time transformations with MapRTTransformer and linked features across runs with FeatureLinkerUnlabeledQT. The “No paper” workflow also used MapAlignerIdentification to identify alignment anchors. In the “Specified tool” condition, the agent ran the integrated OpenMS ProteomicsLFQ workflow for feature detection, retention-time alignment, cross-run feature linking, and protein quantification (Figure 5b).

**Figure 5.**
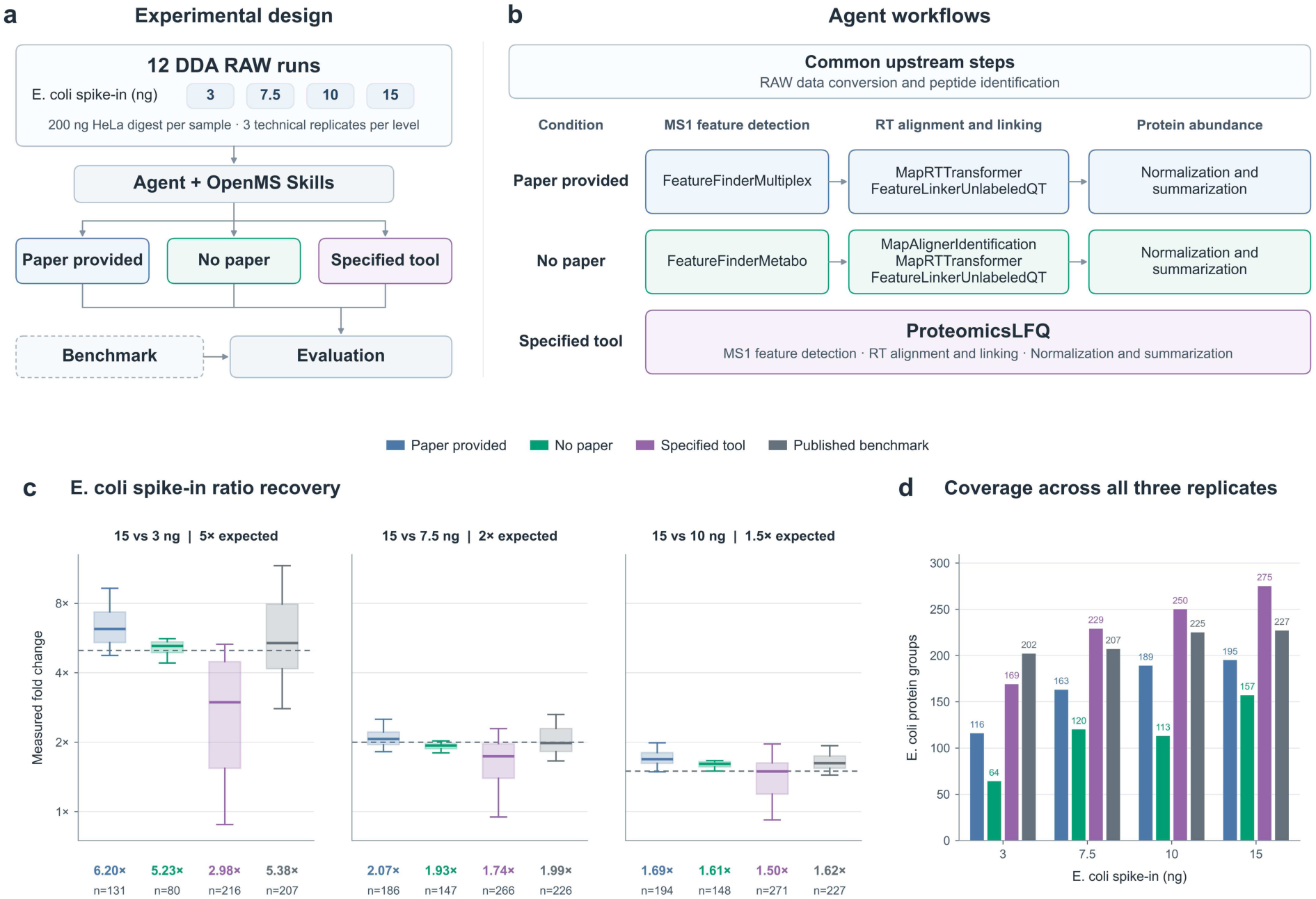
Label-free protein quantification from DDA RAW files using OpenMS Skills. (a) Analysis design for 12 data-dependent acquisition (DDA) runs spanning four *E. coli* spike-in levels (3, 7.5, 10, and 15 ng) in a constant HeLa background, with three technical replicates per level. In “Paper provided,” the AI agent used the original paper and methods supplement as guidance. In “No paper,” the agent received the experimental design and analysis goals and independently chose the tools and assembled the quantification workflow. In “Specified tool,” the agent received the same study information as in “No paper” and was directed to use ProteomicsLFQ. (b) Workflows executed by the agent, from RAW file conversion and peptide identification to protein quantification. (c) Distributions of *E. coli* protein-group fold changes for 15 ng versus each lower spike-in level, with the published benchmark shown for comparison. For each box, *n* indicates the number of protein groups included in the comparison. Boxes span the interquartile range, whiskers span the 10th-90th percentiles, and dashed lines indicate the expected fold changes. (d) Number of *E. coli* protein groups quantified in all three technical replicates at each spike-in level.

We evaluated fold-change recovery against the expected *E. coli* spike-in ratios of 5, 2, and 1.5 (Figure 5c). For the fivefold contrast, the workflow in the “No paper” condition gave the closest median estimate (5.23) and a narrower interquartile range of protein-group fold changes than the workflow in the “Paper provided” condition, which gave a median of 6.20. The published analysis gave a median of 5.38, and the “Specified tool” workflow underestimated the change at 2.98. For the two smaller contrasts, all three agent workflows and the published analysis gave median estimates close to the expected ratios. The close fold-change recovery in “No paper” was accompanied by lower coverage, with fewer *E. coli* protein groups quantified in all three technical replicates at each spike-in level than in the other agent workflows (Figure 5d). Fold-change estimates were more similar across workflows when the comparison was restricted to the same protein groups and technical replicates (Supplementary Figure 2a). Differential abundance analysis detected the expected increase in *E. coli* protein abundance, with human protein fold changes centered near one (Supplementary Figure 2b).

These results show that an AI agent equipped with OpenMS Skills can turn an experimental design and analysis goal into a complete label-free protein quantification workflow. The agent selected and integrated tools to process raw mass spectrometry data and estimate protein abundances that reflected the expected changes across spike-in levels. Researchers can choose among the resulting workflows and tailor the analysis to their goals by specifying methods or tools.

## Discussion

Our results show that AI agents can use a collection of skills to execute established mass spectrometry methods, build workflows tailored to individual experiments, and develop new analytical methods. The appropriate workflow depends on the experimental design, the characteristics of the data, and the scientific question. With OpenMS Skills, researchers can specify particular tools or methods, or simply state the analytical goal and leave the entire workflow design to the agent. Methods developed for a specific analytical problem can then be added to the collection as reusable skills that researchers and agents can apply or adapt in subsequent studies.

Reusable skills give agents access to the procedural knowledge needed to run established tools and workflows. Tool-specific instructions provide a starting point for configuring and running a tool, which may help explain the efficiency gains observed in the TOPP benchmark. At the workflow level, the repeated OpenLipid runs illustrate how a shared procedure can support consistent results across independent agent sessions. This consistency matters in multistep analyses, where decisions made early in the workflow can affect subsequent steps.

An agent-native interface gives researchers control over how much of a workflow to specify. They can prescribe methods that are important for consistency across studies and delegate other decisions, such as how to combine tools for a particular dataset. The appropriate level of guidance depends on the goal, from applying an established protocol to exploring how available methods can answer a new question. The label-free proteomics benchmark illustrates how workflows built under different levels of guidance can be evaluated against the same quantitative reference.

AI agents can also develop new methods when an analytical question calls for a different approach. ChatMRM illustrates this possibility in targeted peptide identification, where researchers may need to examine the evidence supporting individual peak assignments. ChatMRM recovered nearly all manually annotated peaks at a low empirical false discovery rate and performed comparably to DeepMRM. Its LLM-based design offers a way for researchers to inspect their results by asking, in natural language, which chromatographic features support a selected peak. Packaging the method as a reusable skill makes it available for subsequent analyses and provides a starting point for adaptation to related tasks.

OpenMS Skills provides a framework in which AI agents can use established mass spectrometry software, interpret experimental signals, and develop methods for new analytical questions. Researchers can guide key analytical decisions and contribute methods of their own. By making procedures developed in one study available for others to evaluate, adapt, and reuse, OpenMS Skills allows researchers and agents to build on each other’s work across experiments and laboratories. This could accelerate mass spectrometry research by reducing the time needed to develop and apply methods for new experimental questions.

## Supplementary Information

## Supplementary Information

**Supplementary Figure 1.**
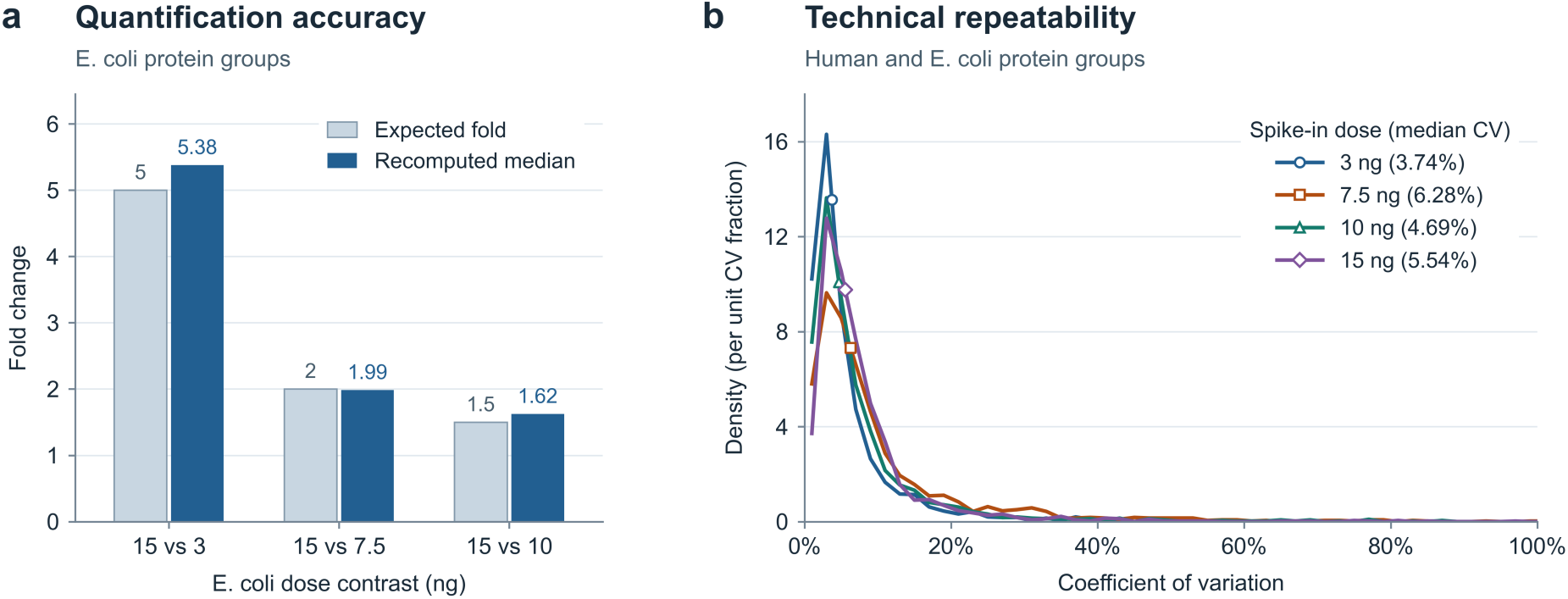
AI agent reproduction of published label-free protein quantification results. The agent recalculated fold changes and coefficients of variation (CVs) from the published protein abundance table. (a) Expected and recalculated median fold changes for *E. coli* protein groups at 15 ng versus 3, 7.5, and 10 ng. Fold changes were calculated from mean abundances for protein groups with at least two valid technical replicates at each level. (b) CV distributions for human and *E. coli* protein groups quantified in all three technical replicates at each spike-in level. Symbols mark the median CVs.

**Supplementary Figure 2.**
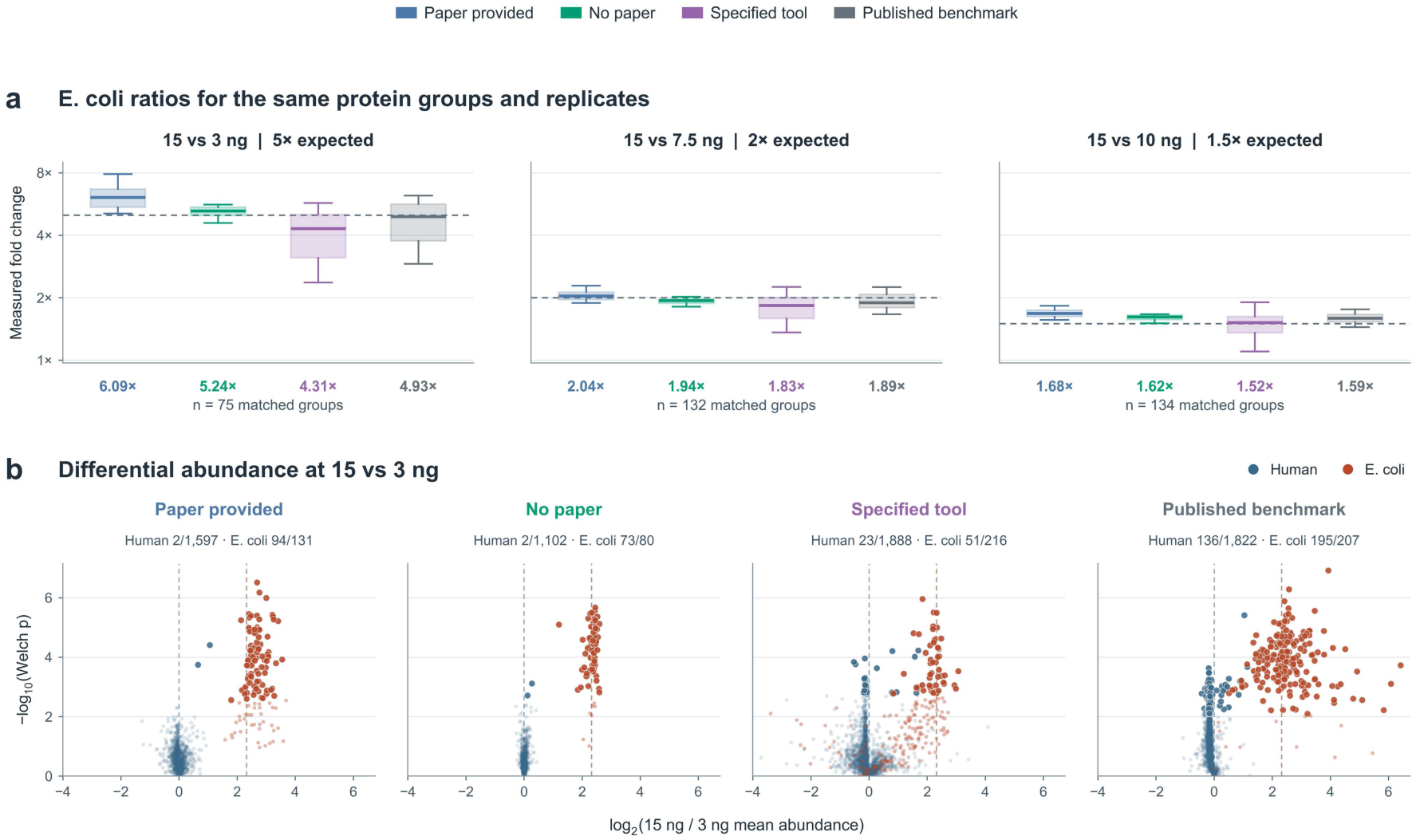
Matched-group fold-change and differential abundance analyses. (a) E. coli protein-group fold changes for 15 ng versus 3, 7.5, and 10 ng. The comparison used protein groups with identical UniProt accession membership across all four workflows and the same valid technical replicates for each group and contrast. Boxes span the interquartile range, and whiskers span the 10^th^-90^th^ percentiles. (b) Volcano plots of differential abundance for human and *E. coli* protein groups in the 15 versus 3 ng contrast. Larger points indicate protein groups with q ≤ 0.05 after Benjamini-Hochberg correction. Dashed lines in both panels indicate the expected fold changes.

